# Regulation of Coronary BK Channel α-Subunit Expression and Function by the RNA-Binding Protein Sorbs2 in Type 1 Diabetes Mellitus

**DOI:** 10.64898/2026.12.02.770852

**Authors:** Xiaowei Xiong, Xiaojing Sun, Brooke R. Laabs, Richard C. Daly, Kevin L. Greason, John M. Stulak, Paul C. Tang, Philip J. Spencer, Phillip G. Rowse, Joseph J. Maleszewski, Yong-Mei Cha, Samuel J. Asirvatham, Hon-Chi Lee, Tong Lu

## Abstract

The vascular large-conductance Ca^2+^-activated K^+^ (BK) channel, composed of pore-forming α-subunits (BK-α) and regulatory β1-subunits (BK-β1), plays a pivotal role in maintaining vascular homeostasis. BK channel dysfunction has been implicated in the development of cardiovascular complications associated with diabetes mellitus. Src homology 3 domain-containing protein 2 (Sorbs2) has emerged as an important regulator of BK-α expression and function in type 2 diabetic vessels. However, the mechanisms by which Sorbs2 regulates BK-α expression in vascular smooth muscle cells (SMCs) remain poorly understood. Whether Sorbs2-associated BK-α dysregulation contributes to vascular dysfunction in type 1 diabetes (T1D) has not been determined. In this study, we investigated the underlying mechanisms of Sorbs2 in regulating coronary BK-α expression and function observed in human T1D and in non-obese diabetic (NOD) mice, a well-established autoimmune model of T1D. We found that Sorbs2 protein expression was significantly decreased in the coronary arteries of T1D patients and NOD mice. This reduction was associated with decreased BK-α expression, diminished Ca^2+^-dependent BK channel activity, and impaired BK channel-mediated vasodilation. Mechanistically, RNA-binding assays revealed that Sorbs2 directly binds to the 5’- and 3’-UTRs of BK-α mRNA, whereas no interaction was detected with BK-β1 mRNA. Consistent with this finding, Sorbs2 silencing significantly reduced BK-α mRNA and protein expression in coronary arterial SMCs. These findings demonstrate that NOD mice recapitulate the BK channel abnormalities observed in human T1D. As an RNA-binding protein, Sorbs2 regulates BK-α expression at the post-transcriptional levels. Loss of Sorbs2-mediated signaling contributes to BK channelopathy and coronary microvascular dysfunction in T1D.

## 1. Introduction

Diabetes mellitus (DM), encompassing both type 1 (T1D) and type 2 diabetes (T2D), is a major global health challenge and a leading cause of morbidity and mortality [1]. According to the 2026 National Diabetes Statistics Report, approximately 40.1 million people in the United States are living with DM, including 2.1 million individuals with T1D. The substantial prevalence of disease imposes a profound socioeconomic burden, with an estimated cost of $412.9 billion in 2022 [2]. Both T1D and T2D are associated with a 2- to 10-fold increased risk of cardiovascular disease. However, the pathophysiological mechanisms underlying cardiovascular complications differ significantly between T1D and T2D. Particularly, the corresponding mechanisms in T1D remain largely unresolved.

The large-conductance Ca²⁺-activated K⁺ (BK) channel is a key regulator of vascular smooth muscle cell (SMC) physiology and coronary circulation. Functional vascular BK channels are composed of four pore-forming α subunits (BK-α, encoded by *Kcvma1*) and four regulatory β1 subunits (BK-β1, encoded by *Kcnmb1*) [3]. Vascular BK-α mediates K⁺ efflux across SMCs, leading to membrane hyperpolarization and vasodilation. Co-assembly with BK-β1 markedly increases the voltage and Ca²⁺-sensitivity of the channel, enabling BK channel activation under physiological conditions [3]. Accumulating evidence demonstrates that BK channel dysfunction contributes to coronary vasoconstriction, endothelial dysfunction, and atherosclerosis, thereby promoting the development of coronary heart disease [4, 5]. However, alterations in vascular BK channel expression and function in DM vary among animal models, vascular beds, and stages of disease progression [6]. Despite significant advances in T2D research and clinical management, progress in understanding and treating T1D-associated vascular disease has been more limited, largely because of the smaller patient population and reduced availability of human vascular tissues. There is a critical need for experimental models of T1D that faithfully recapitulate the vascular pathology observed in patients and facilitate mechanistic studies of diabetic vasculopathy. The non-obese diabetic (NOD) mouse is a well-established autoimmune animal model of T1D [7]. It remains unclear whether NOD mice also develop BK channelopathy and vasculopathy observed in the coronary arteries.

Src homology 3 domain-containing protein 2 (Sorbs2) is highly expressed in the cardiovascular system and plays important roles in cytoskeletal organization, cellular signaling, and maintenance of tissue integrity [8]. Our previous studies demonstrated that BK-α mRNA, but not BK-β1 mRNA, is enriched in ribonucleoprotein complexes immunoprecipitated with anti-Sorbs2 antibodies from mouse hearts, suggesting a selective interaction between Sorbs2 and BK-α transcripts [9]. Nevertheless, the molecular mechanisms through which Sorbs2 regulates BK-α expression remain poorly understood. Based on these findings, we hypothesize that Sorbs2 functions as an RNA-binding protein (RBP) that regulates BK-α mRNA expression, thereby modulating coronary BK channel expression and function in T1D.

## 2. Research Design and Methods

### 2.1 Human Atrial Specimens

A total of 49 patients were included in the study, comprising 38 non-DM subjects and 11 patients 8with T1D who underwent coronary artery bypass grafting (CABG) surgery at Mayo Clinic in Rochester (MN). Exclusion criteria included congenital or rheumatic heart disease, uncontrolled hypertension (>160/90 mmHg), severe left ventricular systolic dysfunction (LVEF <40%), advanced renal dysfunction (eGFR <30 mL/min/BSA), thyroid diseases, and other vulnerable conditions. All participants provided written informed consent, and the study was approved by the Mayo Clinic Institutional Review Board (IRB#10-002575).

No significant differences were observed between the two groups regarding age, sex, blood pressure, cardiac and renal function, and the prevalence of hypertension, cardiomyopathy, valvular disease, arrhythmias, persistent or paroxysmal AF, and obstructive sleep apnea syndrome in our study cohort, despite elevated fasting blood glucose levels and HbA1c in T1D patients. The basic clinical characteristics of patients enrolled in this study are presented in Table 1.

**Table 1.** Baseline characteristics of the study cohort (mean ± SD) or n (%)

|  | **Non-DM<br>(n=38)** | **T1D<br>(n=11)** | ***p*-value** |
|---|---|---|---|
| Male, n (%) | 32 (84.21%) | 7 (63.36%) | 0.201 |
| Age, years | 64.79±10.05 | 61.00±10.86 | 0.312 |
| Glucose, mg/dL | 100.95±10.95 | 147.83±48.06* | <0.001 |
| HbA1c, (%) | 5.48±0.42 | 7.60±0.50* | <0.001 |
| Heart rate, bpm | 70.79±14.64 | 75.33±15.67 | 0.458 |
| SBP, mmHg | 126.87±24.06 | 143.17±18.90 | 0.083 |
| DBP, mmHg | 78.47±17.51 | 73.50±23.70 | 0.667 |
| Hypertension, n (%) | 28 (73.68%) | 7 (63.36%) | 0.706 |
| Hyperlipidemia, n (%) | 32 (78.94%) | 6 (54.54%) | 0.094 |
| Arrhythmia, n (%) | 23 (60.53%) | 6 (54.54%) | 0.740 |
| Valvular disease, n (%) | 8 (20.05%) | 3 (27.27%) | 0.692 |
| Cardiomyopathy, n (%) | 3 (7.89%) | 1 (10.00%) | 1.00 |
| OSAS, n (%) | 7 (18.42%) | 3 (27.27%) | 0.672 |
| LVEF (%) | 54.55±10.82 | 54.78±14.02 | 0.728 |
| BUN, mg/dL | 16.84±4.21 | 25.20±12.54 | 0.438 |
| eGFR, mL/min/BSA | 82.89±17.65 | 58.00±34.42 | 0.225 |

Data are presented as (mean ± SD) or patient numbers. Statistical significance was assessed using Student’s t-test or Fisher’s exact test.case numbers. DM, diabetes mellitus; HbA1c, glycated hemoglobin; SBP, systolic blood pressure; DBP, diastolic blood pressure; BUN, blood urea nitrogen; eGFR, estimated glomerular filtration rate; OSAS, obstructive sleep apnea syndrome. \*: *p*<0.05 vs. non-diabetic controls (Student’s t-test with Welch’s correction or Fisher’s exact test).

Coronary arterioles (100-150 μm in diameter) were carefully dissected from atrial appendages for use in functional and molecular studies.

### 2.2 Animals

NOD mice (Catalog #001976), together with male and female non-diabetic wild-type (WT) mice (C57BL/6J) at 8 weeks of age, were purchased from Jackson Laboratory Ltd. (Bar Harbor, ME) and bred at the animal center of Mayo Clinic in Rochester campus (Rochester, MN). All mice were housed under controlled conditions of 20 °C and a 12-h light and 12-h dark cycle, with standard diet and water available in a free manner. Tail blood pressures were monitored weekly using a non-invasive BP system (Kent Scientific, Corp., Torrington, CT). Random blood glucose levels were monitored using an Accu-CHECK Aviva glucose meter (Roche Diabetes Care Inc., Indianapolis, IN). Mice with blood glucose levels greater than 300 mg/dL were classified as diabetic.

Since more than 80% of the female mice developed DM, compared with fewer than 10% of the male mice, only female mice 8-10 weeks after the onset of hyperglycemia were included in this study, and age-matched female non-diabetic wild-type (WT) mice (C57BL/6J) served as controls [10]. During the time of experiments, mice were sacrificed by intraperitoneal injection of ketamine (100 mg/kg) and xylazine (10 mg/kg). The hearts were rapidly excised, and the coronary arteries were dissected for experiments. All animal protocols were approved by the Mayo Clinic Institutional Animal Care and Use of Committee (IACUC #A00002149) and followed the guidelines of NIH Guide for the Care and Use of Laboratory Animals. The average age, body weight, blood pressure, and random blood glucose levels measured prior to euthanasia are summarized in Table 2

**Table 2:** Baseline characteristics of female NOD mice and WT mice.

| **Variables** | **WT<br>(n=8-12)** | **NOD<br>(n=8-12)** | **p-value** |
|---|---|---|---|
| Age (weeks) | 20.83±0.11 | 20.75±0.13 | 0.9999 |
| Body weight (g) | 23.24±0.26 | 19.23±0.84 | 0.0001 |
| Glucose (mg/dL) | 157.67±3.20 | 600.00±0.00 | <0.0001 |
| SBP (mmHg) | 109.36±2.45 | 155.46±8.17 | 0.0002 |
| DBP (mmHg) | 75.45±2.06 | 127.18±9.10 | 0.0001 |
| MAP (mmHg) | 86.41±1.99 | 136.30±8.68 | 0.0001 |

DBP: diastolic blood pressure; MAP: mean artery pressure; NOD: non-obese diabetic mice; SBP: systolic blood pressure; WT: wild-type mice. Data are presented as mean ± S.E.M. Statistical analyses were conducted using Student’s t-test with Welch’s correction.

### 2.3 Video Microscopy

Coronary vasorelaxation was performed using a videomicroscopy system as we previously reported [9, 11]. Briefly, human coronary arteriole (100-150 µm in diameter) and mouse coronary arteries (90-140 µm in diameter) were dissected and transferred to a vessel chamber filled with Krebs solution containing (in mM): NaCl 118.3, KCl 4.7, CaCl_2_ 2.5, MgSO_4_ 1.2, KH_2_PO_4_ 1.2, NaHCO_3_ 25.0, and dextrose 11.1, pH 7.4 with NaOH. Vessels were perfused with oxygenated Krebs solution (20% O_2_+5% CO_2_, balanced with N_2_) and equilibrated at 37 °C under 60 mmHg for 30∼60 min. Endothelin-1 (ET-1, 10 nM) was then applied to pre-constrict the vessels to 50%-70% of passive diameter. Vasodilation to NS1619 (a BK channel activator) at concentrations ranging from 10^-9^ to 10^-5^ M was measured. At the end of the experiment, vessels were constricted with 100 mM KCl and then maximally dilated with Ca^2+^-free solution. Vessels that leaked, failed to constrict by at least 50% in response to 10 nM ET-1 or failed to dilate in Ca²⁺-free Krebs solution were excluded from the experiments.

### 2.4 Coronary Arterial Smooth Muscle Cell Isolation

Single coronary SMCs were enzymatically isolated in three steps with 3 min of each using a shaking water bath at 37 °C as previously described [12]. First, vessels were incubated in 100 µL dissociation buffer (in mM, NaCl 145.0, KCl 4.0, MgCl_2_ 1.0, CaCl_2_ 0.05, HEPES 10.0, Glucose 10.0, pH 6.9 with NaOH) containing 1 mg/ml BSA (Catalog #78H0698, Sigma-Aldrich Inc., St. Louis, MO). The vessels were transferred to 100 µL of the same buffer supplemented with 1.0 mg/ml BSA, 1.5 ml/ml papain (Catalog #SLBG5319V, Sigma-Aldrich Inc.), and 1.0 mg/ml dithiothreitol (Catalog #0001394292, Fluka Chemie GmbH, Switzerland). Finally, the vessels were incubated in 100 µL of buffer containing 1.0 mg/ml BSA, 1.0 mg/ml collagenase (Catalog #LS004176, Worthington Biochemical Corp., Lakewood, NJ), 1.0 mg/ml trypsin inhibitor (Catalog #CAS903581-8, Sigma-Aldrich Inc.), and 0.25 mg/ml elastase (Catalog #LS006365, Worthington Biochemical Corp.). The vessels were transferred to the dissociation buffer and blew gently using fire-polished glass pipette. The isolated coronary SMCs were balanced at room temperature (22 °C) for patch-clamp experiments.

### 2.5 Whole-Cell Patch Clamp Recordings

Whole-cell K^+^ currents were recorded in freshly isolated coronary SMCs at room temperature (22 °C) using an Axopatch 200B amplifier and Clampex 10.7 software (Molecular Devices LLC., Sunnyvale, CA), as previously described [9, 13, 14]. Currents were elicited by 10 mV step depolarizations from -40 mV to +150 mV from a holding potential of -60 mV. The bah solution contained (in mM): NaCl 145.0, KCL 4.0, MaCl_2_ 1.0, CaCl_2_ 1.0, HEPES 10.0, Glucose 10.0, pH 7.40 with NaOH. The pipette solution contained (in mM): KCl 140, MgCl_2_ 0.5, Na_2_ATP 5.0, Na_2_GTP 0.5, HEPES 10.0, EGTA 1.0, and CaCl_2_ 0.814 (0.6 µM free Ca^2+^), pH 7.35 with KOH. BK channel currents are defined as iberiotoxin (IBTX)-sensitive K^+^ current components obtained by subtracting the IBTX-insensitive K^+^ current components from total K^+^ currents.

### 2.6 Inside-Out Single Channel Recordings

To validate the Ca²⁺ sensitivity of BK channels, single-channel BK currents were recorded from freshly isolated coronary SMCs using the inside-out patch-clamp configuration as previously reported [13, 14]. The pipette solution contained (in mM): KCl 140.0, CaCl_2_ 1.0, MgCl_2_ 1.0, HEPES 10.0 and EGTA 1.0, pH 7.4 with KOH. The bath solution contained (in mM): KCl 140.0, MgCl_2_ 0.5, EGTA 1.0, and HEPES 10.0, pH 7.35 with KOH. Excised patches were continuously perfused with bath solutions containing various concentrations of free Ca²⁺ (10^-9^ to 10^-4^ M), calculated using the online WebMaxChelator program, at a flow rate of 1 ml/min in a 1-ml recording chamber. Single-channel currents were recorded for 30 s at each Ca²⁺ concentration after complete solution exchange, as previously described [13, 14]. Because Clampex software is limited to analyzing a maximum of eight channels, only excised patches containing fewer than eight BK channels at maximal Po, achieved at 0.1 mM free Ca²⁺, were included in the data analysis. The half maximal effective concentration (EC_50_) of Ca^2+^ was calculated using the Hill equation: Po/nPo=1/(1+([Ca^2+^]/EC_50_)^nH^), where nPo represents the maximal probability (Po), [Ca^2+^] represents free Ca^2+^ concentration, EC_50_ is the concentration at half-maximal effect, and nH is the Hill coefficient.

### 2.7 Reverse Transcription and Quantitative Real-Time Polymerase Chain reaction (qRT-PCR)

BK-α and BK-β1 mRNA expression levels were determined using qRT-PCR as previously reported [15]. Amplification was carried out for 40 cycles under the following conditions: denaturation at 94°C for 15 s, annealing at 58°C for 20 s, and extension at 70°C for 20 s. Relative gene expression levels were calculated using the 2^-ΔΔCt^ method. Oligonucleotide primers were synthesized by IDT Integrated DNA Technologies Inc. (Coralville, IA) and the sequences are listed as follows.

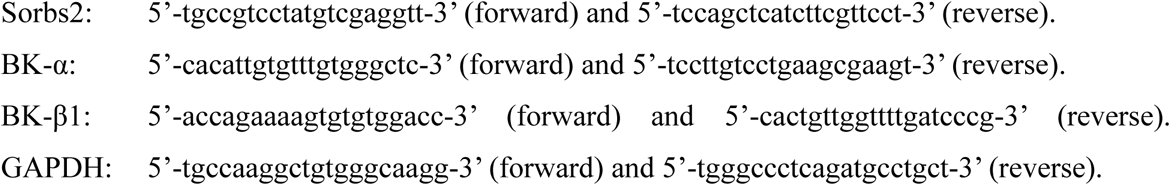

### 2.8 Computational Prediction of Sorbs2-Binding Sites

Sorbs2 binding sites on the 3’ and 5’-untranslated regions (UTRs) of BK-α mRNA (NM_001253358.1) and BK-β1 mRNA (NM_001253361.1) were predicted with the consensus binding motifs using RBPsuite 2.0 webservice [16] and further analyzed using the MEME Suite (v5.5.9) online platform [17]. The five highest-scoring binding sites in the 3’- and 5’-UTRs of BK-α and BK-β1 mRNAs were selected, and the corresponding UTR sequences for each site are listed in Supplemental Table 2.

### 2.9 RNA-Binding Assay

RNA-binding assays were performed according to the manufacturer’s protocol. In brief, genomic regions corresponding to the predicted 5’- and 3’-UTRs of BK-α and BK-β1 were amplified from genomic DNA isolated from mouse coronary SMCs. PCR primers (Supplemental Table 1) were designed to include the T7 RNA polymerase promoter sequence (5’-TAATACGACTCACTATAG-3’) at their 5’ ends, allowing incorporation of the promoter into the amplified DNA templates for in vitro transcription. PCR products (Supplemental Figure 1) were purified using the QIAquick Gel Extraction Kit (Catalog #28744, Qiagen Inc.), followed by ethanol precipitation. Purified DNA templates were transcribed in vitro using the MEGAscript^TM^ T7 Transcription Kit (Catalog #AM1334, Thermo Fisher Scientific Inc., Waltham, MA) to generate RNA transcripts.

The resulting RNA was labeled with biotin at the 3’ end using the Pierce^TM^ RNA 3’ End Desthiobiotinylation Kit (Catalog #20160, Thermo Fisher Scientific Inc.). RNA pull-down assays were performed using the Pierce^TM^ Magnetic RNA-Protein Pull-Down Kit (Catalog #20164; Thermo Fisher Scientific Inc.) [18]. Briefly, biotin-labeled 5’-UTR and/or 3’-UTR mRNA were incubated with nuclear protein extracts prepared from coronary SMCs to allow RNA-protein complex formation. RNA-bound proteins were captured using streptavidin-coated magnetic beads. After extensive washing to remove nonspecific binding, bound proteins were eluted with the non-denaturing biotin elution buffer supplied in the kit and analyzed by Western blotting.

### 2.10 Immunoblot Analysis

Protein levels were determined using immunoblot analysis as previously reported [9]. Arteries were triturated, and protein components were extracted using RIPA solution. Mouse anti-Sorbs2 antibodies (1:1000, Catalog #SAB4200183, Sigma-Aldrich Inc.), rabbit anti-BK-α antibodies (1:500, custom made), rabbit anti-BK-β1 antibodies (1:500, custom made), and mouse anti-GAPDH antibodies (1:5000, Catalog #MA5-15738, Thermo Fisher Scientific Inc., Carlsbad, CA) used in this study were validated as we have previously reported [9, 15]. Optical densities of the bands were measured using Amersham Imager 680 (GE Healthcare Technologies Inc., Chicago, IL). Protein expression was normalized to GAPDH and expressed as relative densitometry units.

### 2.11 Chemicals

Unless otherwise mentioned, all chemicals were purchased from Sigma-Aldrich Inc.

### 2.12 Statistical Analysis

All data are expressed as mean±S.E.M. Normality was assessed using one sample Shapiro-Wilk analysis. For normally distributed data, Students’ t*-*tests were used to compare data between two groups. The Mann-Whitney U test was employed when data did not meet the assumptions of normality. Statistical analysis was conducted using GraphPad Prism 10 software (GraphPad Software Inc., San Diego, CA). A statistically significant difference was defined as p<0.05.

## 3. Results

### 3.1 Reduced BK channel Ca^2+^-sensitivity and in BK channel-mediated vasodilation in the coronary arterioles of T1D patients

We examined BK channel activity and BK channel-mediated vasodilation in freshly isolated coronary arterioles from T1D patients, compared to non-DM subjects. As shown in Figure 1A, inside-out single BK currents were recorded from coronary arteriolar SMCs at +60 mV with various Ca²⁺ concentrations in the bath solution ranging from 10^-9^ M to 10^-4^ M. BK channel openings response to increased Ca^2+^ concentrations were diminished in T1D patients. At 100 μM free Ca^2+^, the Pₒ was 0.92±0.08 in non-DM subjects (n=14) but was significantly reduced to 0.28±0.08 in T1D patients (n=11, p<0.05). The Ca^2+^ EC_50_ was markedly increased in T1D patients (2.98 ±1.15 μM; Hill coefficient, nH=0.96±0.26), compared with non-DM subjects (0.23±0.02 μM; nH=1.80±0.17; p<0.05), indicating impaired BK channel responsiveness to free Ca^2+^, characterized by reduced Ca²⁺ sensitivity and diminished cooperativity of Ca²⁺-dependent activation (Figure 1B). Moreover, NS-1619 induced coronary vasodilation was reduced (Figure 1C). For instance, exposure to 10 µM NS1619 induced vasodilation of 72.11±4.25% in non-DM controls (n=20). This response was significantly reduced in patients with T1D, showing only 28.97±2.98% vasodilation, corresponding to a 59.83% reduction compared to non-DM (n=6, p<0.05).

**Figure 1.**
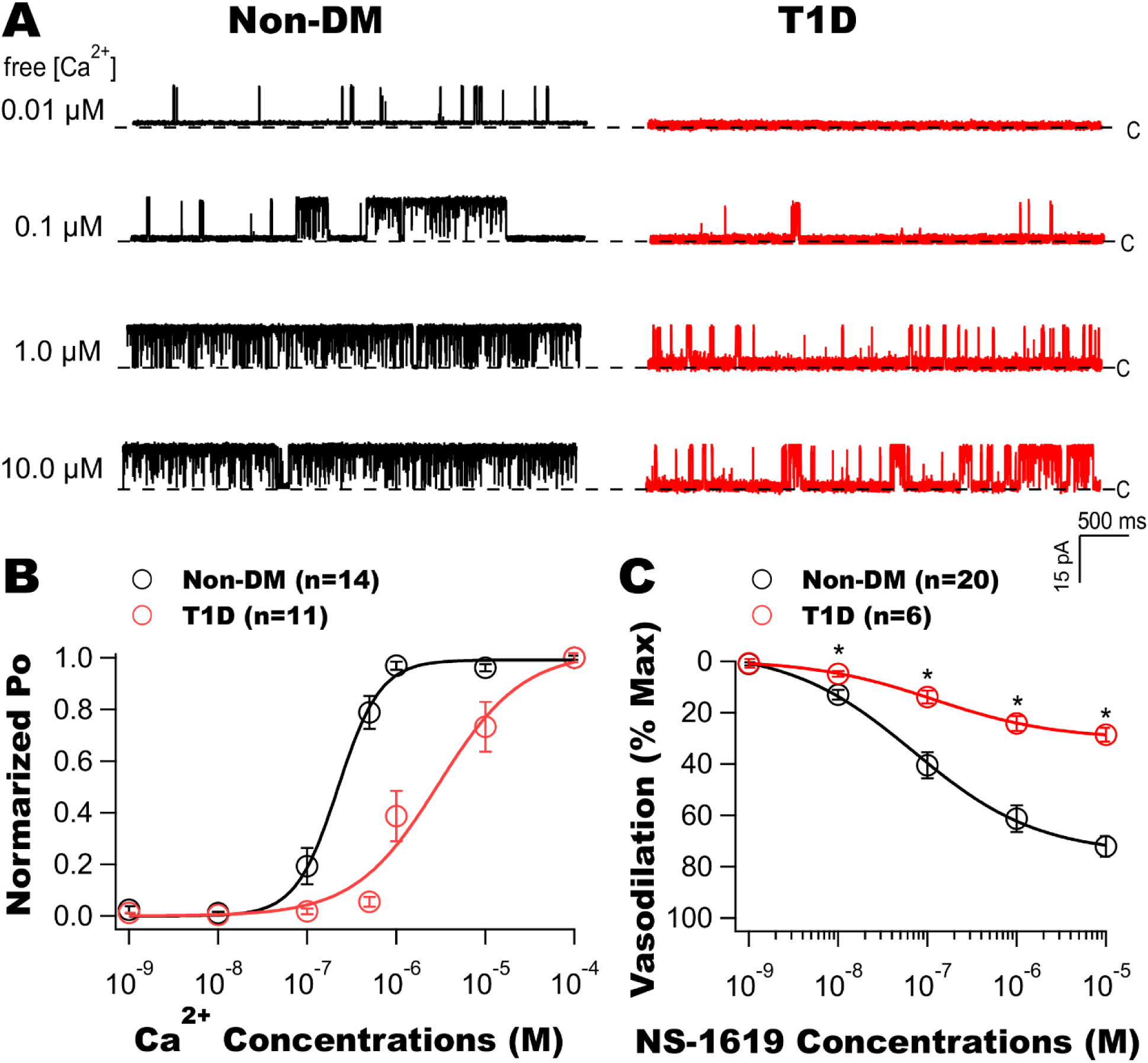
Impaired BK channel Ca^2+^-sensitivity and BK channel-mediated vasodilation in the atrial coronary arterioles of T1D patients. **A:** Representative tracings of inside-out single BK channel currents were recorded at +60 mV in excised patches from freshly isolated coronary arteriolar smooth muscle cells (SMCs) obtained from non-DM individuals and patients with T1D. In non-DM, increasing free Ca²⁺ concentrations in the bath solution led to a robust, dose-dependent increase in BK channel open probability (Po). **B:** Coronary BK channel Ca²⁺-dependent activation was significantly diminished in T1D patients. The relationship between Po and the logarithm of Ca²⁺ concentration was fitted using the Hill equation, illustrating a significantly rightward shift with reduced Hill coefficient in T1D patients. **C**: Coronary vasodilation to NS-1619 was significantly reduced in T1D patients *: p<0.05, T1D vs. non-DM (Student’s t-test with Welch’s correction).

### 3.2 Downregulated Sorbs2 and BK-α mRNA and Protein Levels in Diabetic Patients

We examined the mRNA expression of Sorbs2, BK-α, and BK-β1 in the coronary arterioles isolated from atrial appendages of patients. Patients with T1D exhibited significantly lower BK-α mRNA levels; however, no significant differences were observed in the mRNA expression of Sorbs2 or BK-β1 (Figure 2A).

**Figure 2:**
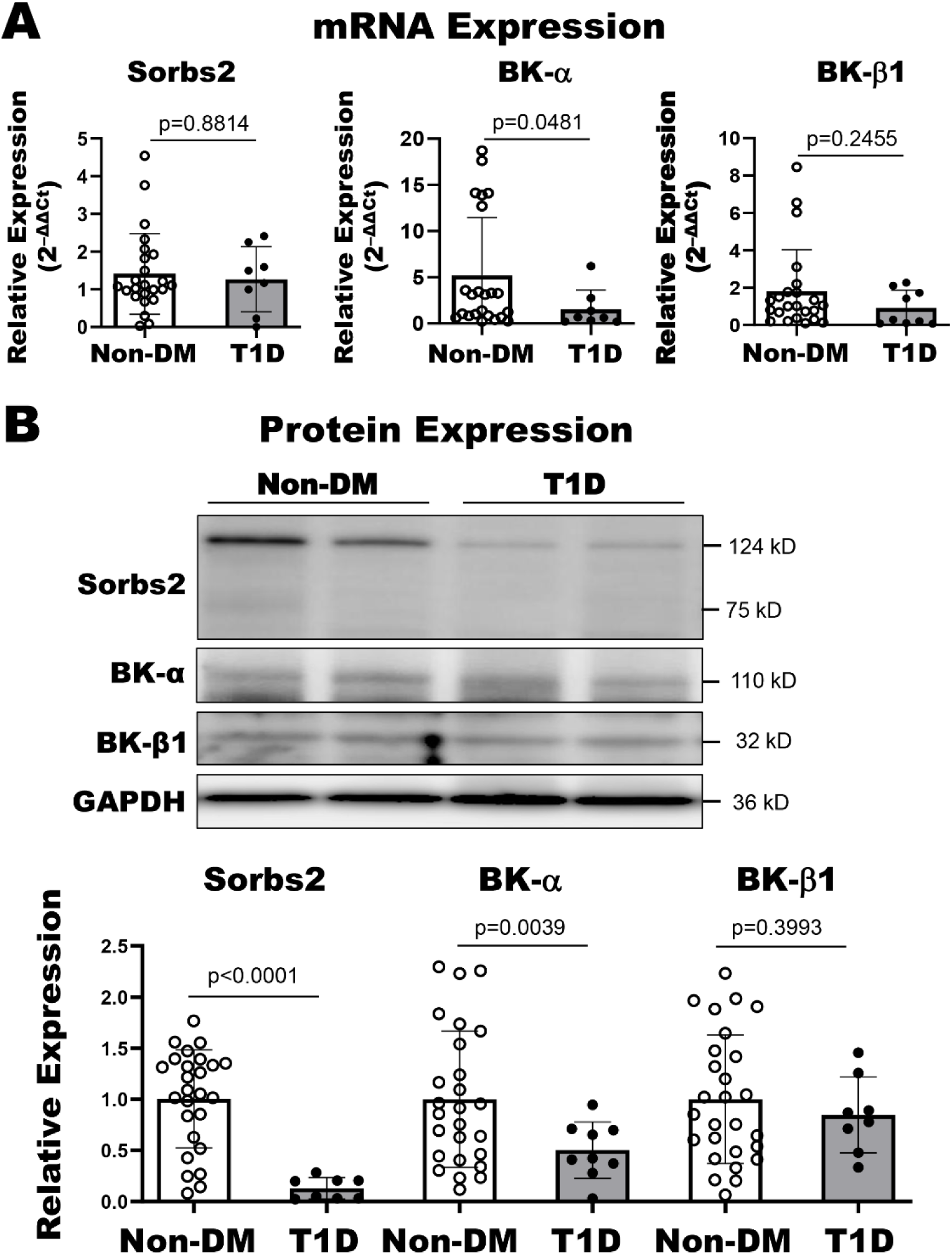
Reduced expression of Sorbs2 and BK-α in patients with T1D. **A**: The mRNA levels of Sorbs2, BK-a, and BK-β1 were determined in the coronary arterioles of T1D (n=8-9), compared to non-diabetic controls (n=26). BK-α mRNA expression is significantly decreased, while Sorbs2 and BK-β1 mRNA expression do not reach statistical significance in T1D patients (the Mann-Whitney U test). **B:** Protein expression of Sorbs2 and BK-α was significantly downregulated, while that of BK-β1 remained unchanged (Student’s t-test with Welch’s correction).

Protein expressions were assessed in atrial papillary muscles containing coronary arterioles. As shown in Figure 2B, Sorbs2 proteins had a major band at 124 kD and their levels were decreased by 73% in T1D patients, accompanied by reductions in BK-α protein levels of 32% in T1D patients, respectively, compared with non-DM controls. In contrast, BK-β1 protein levels were comparable between two groups.

### 3.3 Decrease of BK channel current densities in the coronary arterial SMCs of NOD mice

We evaluated whole-cell BK channel current densities in freshly isolated coronary arterial SMCs. Figure 3A shows raw tracings of total K⁺ currents recorded from coronary SMCs of WT and NOD mice at voltages ranging from -40 mV to +150 mV in 10-mV increments, before and after exposure to 100 nM IBTX. NOD mice exhibited a 50% decrease in the maximal BK channel current densities (defined as IBTX-sensitive K^+^ currents) in coronary SMCs, compared with WT mice. The difference in BK channel current densities between NOD and WT mice across all given voltages is depicted in the current-voltage (I-V) curves (Figure 3B). Impact of BK channel dysfunction was assessed in the coronary arteries of NOD mice in response to NS1619, a commonly used BK channel activator. As shown in Figure 3C, the coronary vasodilation to NS1619 was concentration-dependent with a significant reduction in the maximal vasodilation in NOD mice, compared to WT controls.

**Figure 3.**
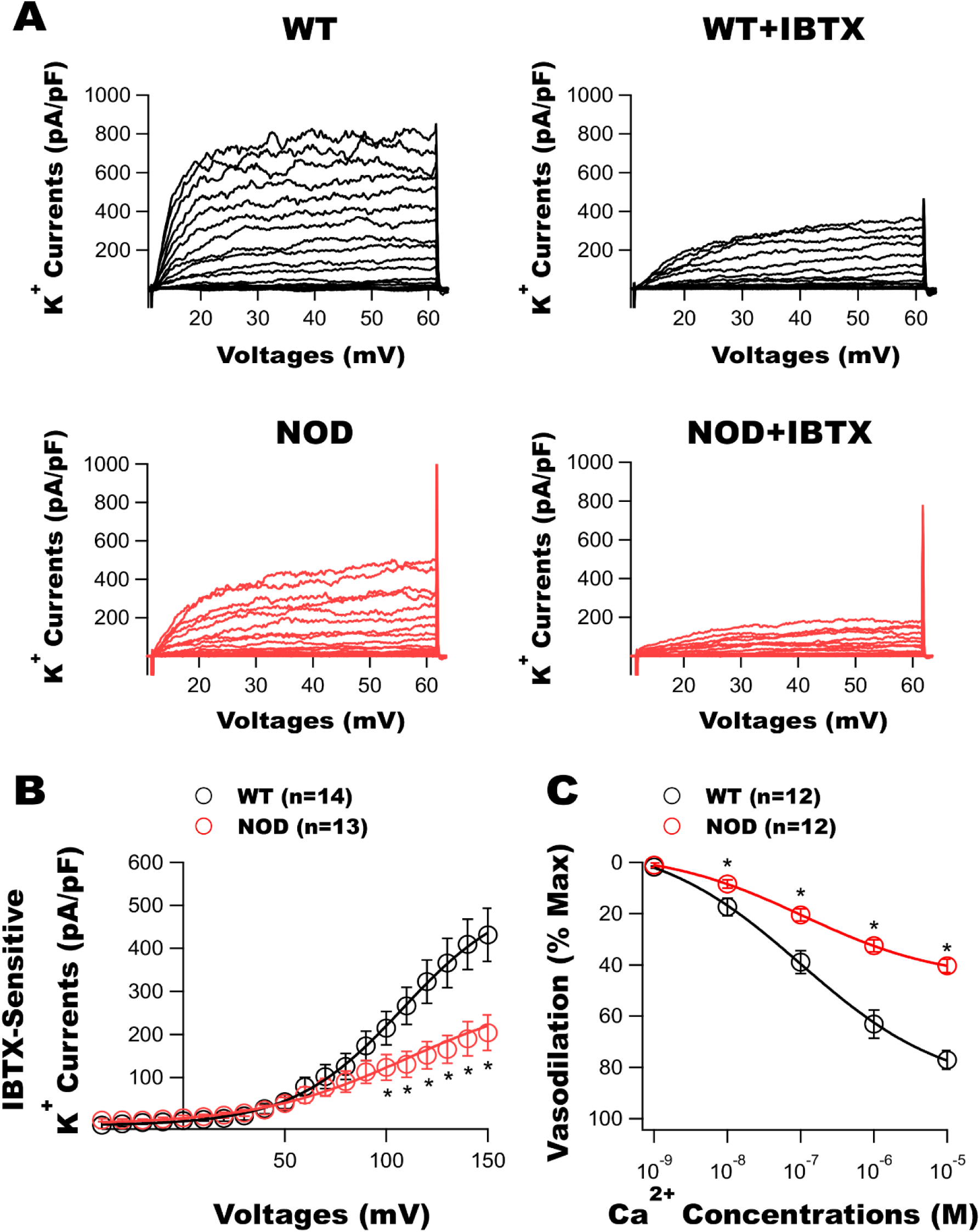
Reduced BK channel current densities and BK channel-mediated vasodilation in the coronary arteries of NOD mice. **A:** Whole-cell K^+^ currents were recorded from freshly isolated coronary SMCs of female WT mice (n=14 cells from 9 mice) and female NOD mice (n=13 cells from 7 mice) before and after the application of 100 nM IBTX (a specific BK channel inhibitor), at testing potentials of -40 mV to +150 mV with a 10-mV increment from a holding potential of -60 mV. **B:** The current-voltage (I-V) curves of coronary BK channels illustrate a significant decrease in the current density in NOD mice, compared to WT control mice. *: p<0.05 vs. controls (Student’s t-test with Welch’s correction). **C:** Freshly isolated coronary arteries from control and NOD mice were exposed to NS-1619 (a BK channel activator) at various concentrations from 10^-9^ M to 10^-5^ M. The coronary vasodilation to NS-1619 was impaired in NOD mice, compared to WT controls. *: p<0.05 (Student’s t-test with Welch’s correction).

### 3.4 Reduction of BK channel Ca^2+^-sensitivity in the coronary SMCs of NOD mice

Figure 4 shows representative raw traces of single BK channel currents continually recorded from an inside-out patch excised from a freshly isolated coronary SMC at +60 mV under various Ca^2+^ concentrations. The Po of BK channel increased in control mice with a Ca^2+^ concentration-dependent manner, but the Ca^2+^ effect on channel Po was diminished in NOD mice. The Ca^2+^ EC_50_ for BK channel activation was 0.33±0.05 µM in WT mice (n=10) but increased to 0.87±0.22 µM in NOD mice (n=10 mice, p<0.05), and this was accompanied by a reduced Hill coefficient (nH=3.08±0.26 of control and 1.61±0.13 in NOD, p<0.05).

**Figure 4.**
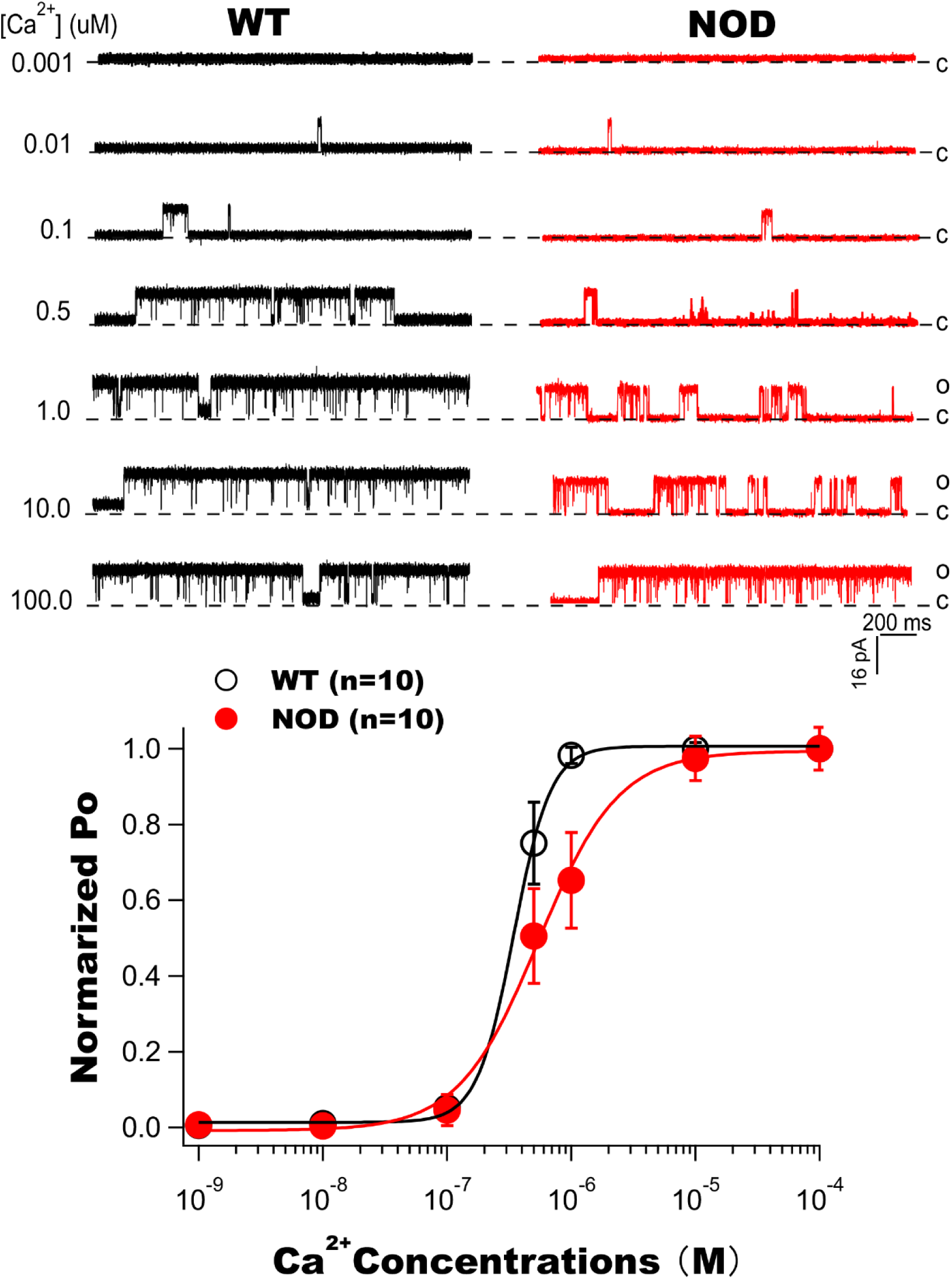
Impaired BK channel Ca^2+^-sensitivity in the coronary arterial smooth muscle cells of NOD mice. Single channel currents were recorded from freshly isolated coronary SMCs of WT and NOD mice in inside-out configuration at +60 mV with various Ca^2+^ concentrations in bath solutions. In control mice, the channel open probability (Po) was robustly augmented in response to increased free Ca^2+^ concentrations, while the effect of Ca^2+^ on channel Po was significantly reduced in NOD mice. The Ca^2+^ EC_50_ was calculated using the Hill equation and was 0.33±0.05 µM in WT mice and 0.87±0.22 µM in NOD mice, respectively (n=10 mice for both groups, p<0.05, Student’s t-test), accompanied by decreased the Hill coefficient of 3.08±0.26 of controls and 1.61±0.13 in NOD, p<0.05 (Student’s t-test with Welch’s correction).

### 3.5 Downregulation of Sorbs2 and BK channel expression in coronary arteries of NOD mice

We examined the expression of Sorbs2, BK-α, and BK-β1 in the coronary arteries of NOD mice. The mRNA levels of Sorbs2, BK-α, and BK-β1 were significantly reduced by 45.39%, 40.11%, and 47.77%, respectively, compared to controls (Figure 5A). Similar observations were found in Sorbs2 and BK-α protein expressions. Notably, two immunoreactive bands at approximately 75 kDa and 124 kDa were detected using anti-Sorbs2 antibodies, with the 75 kDa isoform predominating in the coronary arteries of NOD mice. There were marked reductions of Sorbs2 protein levels by 71.24% for the 75 kDa band and 32.09% for the 124 kDa band, accompanied by 51.13% decreases in BK-α expression with no changes in BK-β1 protein levels, in the coronary arteries of NOD mice compared to WT controls (Figure 5B). These results indicate that BK channel dysfunction in NOD mice is primarily attributable to abnormalities in the BK-α subunit, similar to those observations from T1D patients.

**Figure 5.**
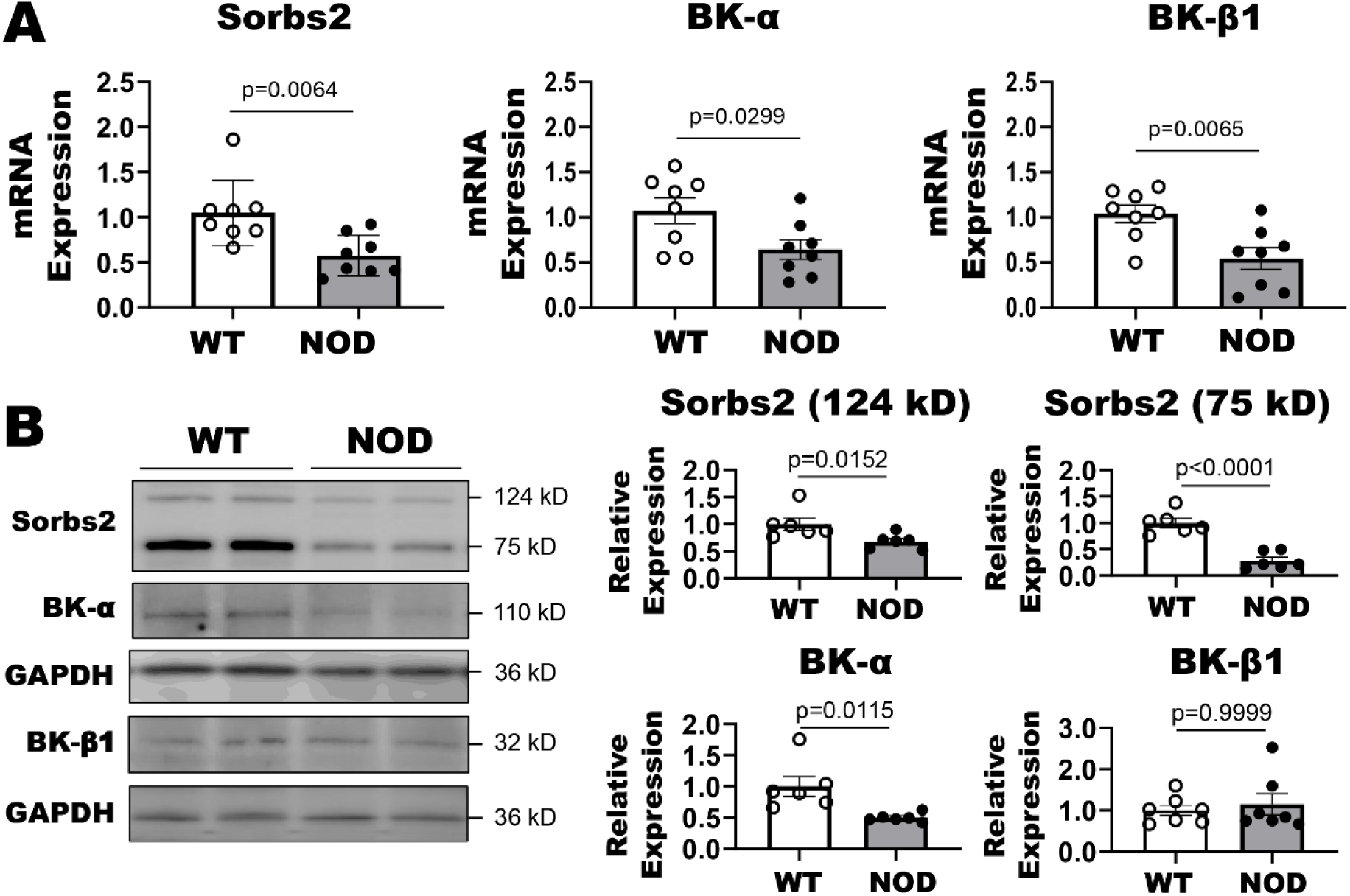
Reduced mRNA and protein expression of Sorbs2 and BK channel subunits in the coronary arteries of NOD mice. A: mRNA levels of Sorbs2 were significantly decreased by 45.39%, accompanied by 40.11% and 47.77% reduction of BK-α and BK-β1 mRNA expression in the coronary arteries of NOD mice, compared to WT controls (Student’s t-test or the Mann-Whitney U test). B: Western blot analysis reveals the protein bands of interests. Two protein bands at approximately 75 kDa and 124 kDa are detected using a mouse anti-Sorbs2 antibody, with the 75 kDa band showing greater intensity. The protein levels of Sorbs2 and BK-α are significant downregulation without altering BK-β1 in the coronary arteries of NOD mice, compared to those of WT controls. Groups data with statistical analysis are illustrated in bar graphs (Student’s t-test or the Mann-Whitney U test).

### 3.6 Identification of Sorbs2 binding sites on the 3’- and 5’-UTR of BK-α mRNA

The physical interactions between Sorbs2 protein and the UTR fragments of BK-α and BK-β1 mRNA were assessed using the RNA pull-down assay. Based on computational predictions, the five highest-scoring binding sites within the 3’- and 5’-UTRs of BK-α and BK-β1 mRNAs were selected, and the corresponding segments were amplified and purified (Supplemental Figure 1). Sorbs2 protein was detected in biotinylated RNA-protein complexes containing the 5’-UTR fragment 1 and the 3’-UTR fragments 2, 3, 4, and 5 of BK-α mRNA, corresponding to the binding motifs GWGSCSCU, CCAGMUCAGG, CACCYA, SARAGY, and SUAAMC, respectively (Figure 6A). Motif analysis using the MEME Suite online platform revealed that these Sorbs2-binding motifs exhibited the highest positional significance (p<0.0001). However, no Sorbs2-binding sites were identified in the UTRs of BK-β1 mRNA (Figure 6B). Thess results indicate that Sorbs2 fucntions as an RBP in directly modualting BK-α mRNA expression, but not BK-β1 regulation, in vascualr SMCs.

**Figure 6:**
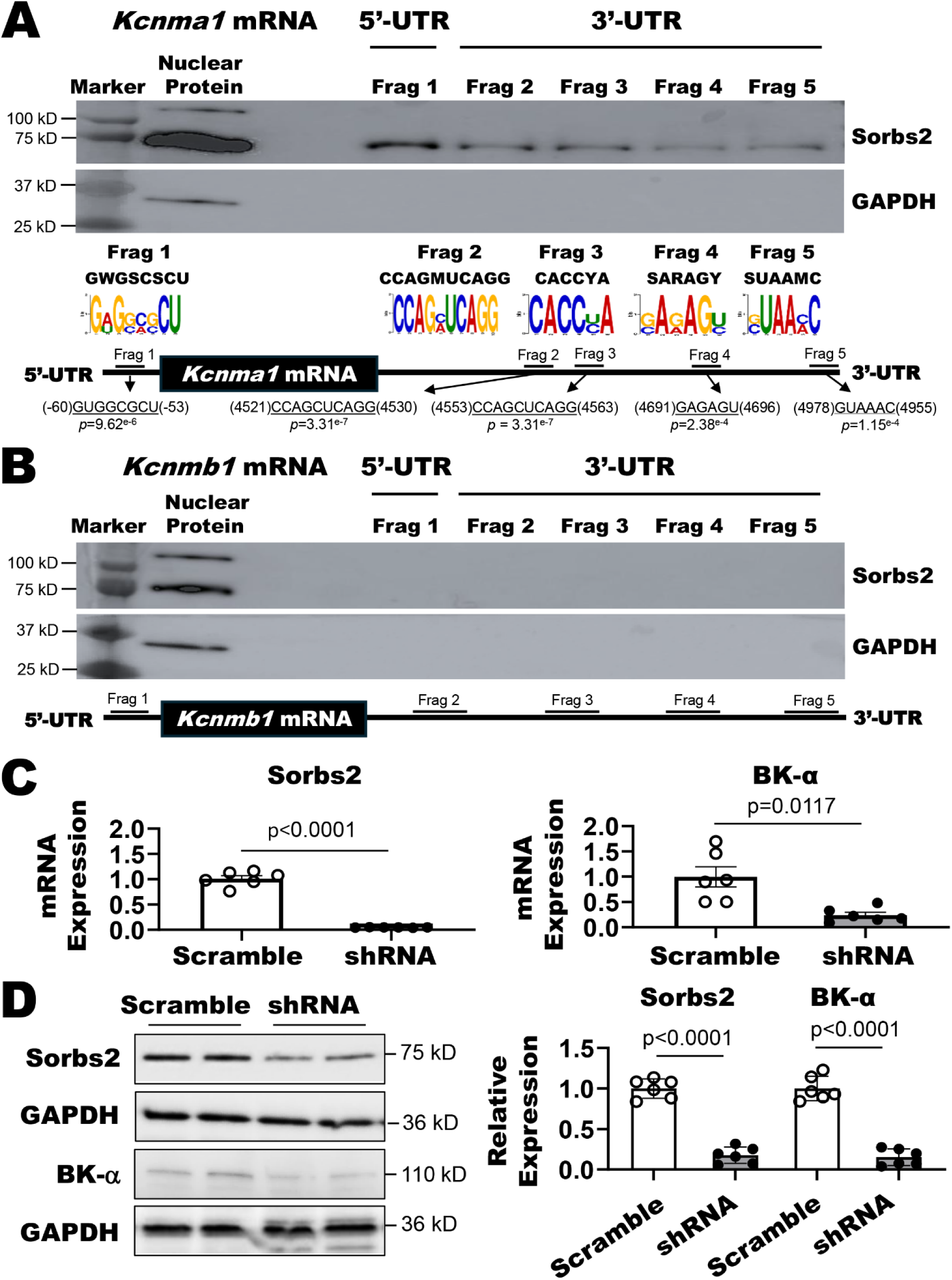
Sorbs2 binding to the 3’- and 5’-UTRs of *Kcnma1* mRNA and regulating BK-*α* expression in coronary arterial SMCs. **A:** Mouse genomic DNA was isolated from mouse coronary SMCs. Potential RNA-binding sites of *Kcnma1* and *Kcnmb1* mRNA UTRs are predicted using the MEME Suite online tools. One 5’-UTR fragment 1 (Frag 1) and four 3’-UTR fragments of BK-α mRNA (Frag 2, 3, 4, and 5) containing the Sorbs2 binding sites were amplified and then incubated with nuclear proteins. RNA-bound proteins were pulled down using streptavidin magnetic beads and detected with anti-Sorbs2 antibodies. Sorbs2 proteins were detected in all fragments of *Kcnma1* mRNA. Nuclear protein precipitates served as positive controls. The specific RBP-binding motifs, including GWGSCSCU, CCAGMUCAGG, CACCYA, SARAGY, and SUAAMC involved in the interaction between Sorbs2 protein and BK-α mRNA, were analyzed using the MEME Suite webservice, where A = adenine, C = cytosine, G = guanine, U = uracil, and the ambiguous codes M = A or C, S = C or G, W = A or U, Y= C or U, according to the IUPAC nucleotide ambiguity conventions. All identified motif matches were highly significant, with positional p<0.0001. **B:** No Sorbs2 protein was detected in RNA pulldowns performed with either the 5’-UTR or the 3’-UTR fragments of *Kcnmb1* mRNA. **C:** After a 48-h transduction with Ad-Sorbs2 shRNA (50 MOI), Sorbs2 mRNA expression was decreased by 95.12%, resulting in a 75.65% reduction in BK-α mRNA expression in cultured mouse coronary SMCs, compared to cells with Scramble RNA transduction. **D:** Simialry, silencing of *Sorbs2* produced a 82.42% and 84.84% downregulation in Sorbs2 and BK-α protein expression levels, compared to control cells. Group results and statistical significance are shown in bar graphs (Student’s t-test or the Mann-Whitney U test).

### 3.7 Regulation of BK-*α* mRNA expression by Sorbs2 *in vitro*

To confirm that Sorbs2 deficiency mediates the downregulation of BK-α expression *in vitro*, we assessed BK-α mRNA and protein levels in cultured mouse coronary SMCs after Sorbs2 silencing. As shown in Figure 6C and 6D, 48 h after transduction with Ad-Sorbs2 shRNA (50 MOI) resulted in a 95.12% reduction and 82.42% reduction in Sorbs2 mRNA and protein expression, accompanied by a 75.65% decrease and 84.84% decrease in BK-α mRNA and protein levels, respectively. These findings demonstrate that Sorbs2 directly regulates BK-α mRNA and protein expression in coronary SMCs.

## 4. Discussion

In this study, we investigated the role of Sorbs2 in regulating BK channel expression and function in the coronary arteries of T1D. Several key findings emerged. First, Sorbs2 protein expression was markedly reduced in the coronary arteries of both T1D patients and NOD mice, concomitant with decreased BK-α expression, whereas BK-β1 expression remained unchanged. Second, coronary BK channel current density and Ca^2+^-sensitivity were significantly diminished in T1D, leading to attenuated BK channel-mediated coronary vasodilation. Third, Sorbs2 protein directly binds to both the 5’- and 3’-UTRs of BK-α mRNA, but not to those of BK-β1 mRNA, thereby selectively regulating BK-α expression in coronary SMCs. These findings identify Sorbs2 as a novel RNA-binding protein involved in the post-transcriptional regulation of BK-α expression. Hence, Sorbs2 deficiency contributes to BK channel dysfunction and coronary vasculopathy in T1D. Figure 7 outlines the key mechanisms underlying Sorbs2 deficiency-induced BK channelopathy and coronary vasculopathy in T1D.

**Figure 7:**
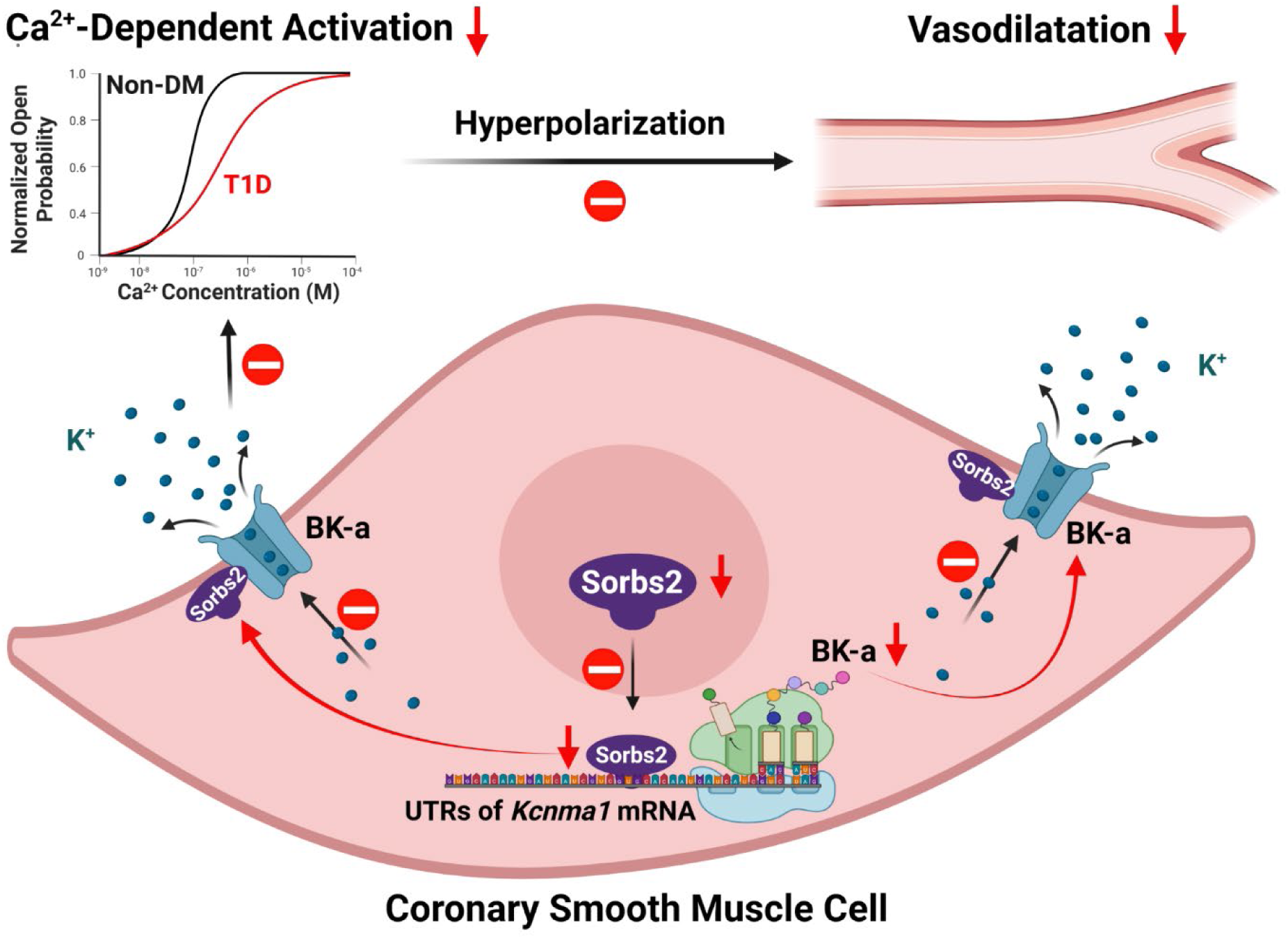
Key mechanisms underlying Sorbs2 deficiency-induced BK channel dysfunction in T1D coronary arteries. Coronary BK channels are composed of four pore-forming BK-α subunits and four regulatory BK-β1 subunits arranged in a 4:4 stoichiometry. Upon activation, BK channels mediate K⁺ efflux, leading to membrane hyperpolarization of coronary SMCs and subsequent coronary vasodilation. Sorbs2 functions as an RNA-binding protein that regulates BK-α expression through direct interactions with the 3’- and 5’-untranslated regions (UTRs) of BK-α mRNA. In addition, Sorbs2 enhances BK-α Ca²⁺ sensitivity through its interaction with the Ca²⁺-binding bowl domain. In T1D, Sorbs2 deficiency results in reduced BK-α expression, impaired Ca²⁺-dependent BK channel activation, and attenuated BK channel-mediated coronary vasodilation, ultimately contributing to BK channelopathy and coronary vasculopathy.

BK channel dysregulation is a hallmark of diabetic vascular pathology [9, 12, 15, 19–24]. However, the mechanisms underlying vascular BK channel dysfunction in DM are complex and differ between T1D and T2D. In T2D, BK channel impairment is primarily associated with metabolic stress, insulin resistance, obesity-related inflammation, and enhanced oxidative stress, which promote post-translational modifications of BK channel subunits and downregulation of BK-β1 expression, whereas the mechanisms in T1D remain less well understood but appear to involve chronic hyperglycemia-induced oxidative stress and loss of insulin signaling [6]. In this study we observed that coronary BK channelopathy is primary attributed to reduced BK-α expression in T1D patients. Owing to the limited availability of vascular tissues from T1D patients, there is a critical need for experimental models that more accurately recapitulate the vascular abnormalities observed in human T1D.

NOD mice have become one of widely used animal models for studying pancreatic β-cell loss, autoimmune-mediated DM, and other immune abnormalities associated with T1D [7]. NOD mice carry a mutation in exon 2 of the *CTLA-4* gene that impairs regulatory T-cell function, promotes autoreactive T-cell responses, and develop spontaneous autoimmune response, exhibiting leukocytic infiltration of pancreatic islets and progressive insulitis and recapitulating several key immunopathological features of human T1D [7]. Meanwhile, NOD mice displayed significant elevations in systolic, diastolic, and mean arterial blood pressure, consistent with increased vascular resistance and underlying vascular dysfunction [25]. In this study, we demonstrated that NOD mice recapitulate the BK channel pathology observed in human T1D, including reduced BK-α expression, impaired Ca^2+^-sensitivity, and attenuated BK channel-mediated coronary vasodilation. Therefore, NOD mice represent a valuable model for studying the mechanisms underlying T1D-associated cardiovascular complications and for evaluating potential therapeutic interventions. In contrast, Streptozotocin (STZ)-induced T1D is another widely used experimental model of T1D that results from chemical β-cell destruction rather than autoimmune-mediated β-cell loss. It is important to note that, because of the potential vascular toxicity of STZ, this model may exert off-target vascular effects independent of hyperglycemia. We have reported that STZ-induced BK channel pathology is mainly attributed to loss of BK-β1 expression, while BK-α expression remains unchanged in coronary arteries [20–22]. Therefore, the STZ-induced T1D model does not fully manifest the BK channel abnormalities observed in human T1D.

Sorbs2 is densely expressed in cardiovascular system, playing an important role in cellular signal transduction and cardiovascular function [8, 26]. We have previously reported that the SH3 domain of Sorbs2 physically interacts with the Ca²⁺-binding bowl of BK channel, a critical Ca^2+^-binding structure within the BK-α gating ring, modulating the channel Ca^2+^-sensitivity, and that loss of Sorbs2 reduces BK channel sensitivity to Ca^2+^ activation [9]. In this study, we found that the expression of Sorbs2 was significantly downregulated in the coronary arteries of both T1D patients and NOD mice. Thus, Sorbs2 deficiency may represent an important regulator contributing to impaired Ca^2+^-dependent activation of BK channels in T1D vessels.

The molecular mechanisms underlying the regulation of BK channel expression by Sorbs2 in vascular SMCs are complex. As a cytoskeletal protein, Sorbs2 plays roles in maintaining cytoskeletal structure, promoting cell adhesion, and supporting signaling scaffolds [8]. Recently, Sorbs2 was shown to be an RBP that regulates tumor-suppressive gene expression [27–29]. RBP binding within the 5’-UTR can primarily modulate translation initiation, whereas RBP interactions within the 3’-UTR can regulate mRNA stability, localization, and translational efficiency [30]. Importantly, RBPs can facilitate gain-of-function or loss-of-function regulation, and this mechanism has emerged as a novel pathogenic process in numerous diseases [31]. In this study, we further demonstrate that Sorbs2 directly binds RBP recognition motifs in the 5’- and 3’-UTRs of BK-α mRNA, namely GWGSCSCU, CCAGMUCAGG, CACCYA, SARAGY, and SUAAMC. No such interaction was detected in the UTRs of BK-β1 mRNA, consisted with our previous results from RNA immunoprecipitation assay [8, 9]. The reduction in BK-β1 mRNA levels observed in the coronary arteries of NOD mice may be mediated by additional signaling pathways known to regulate BK-β1 transcription in the diabetic vasculature [6]. Nevertheless, our findings provide mechanistic insight into the regulation of BK-α expression by Sorbs2 and establish Sorbs2 as an important regulator of vascular BK channel function. Targeting vascular Sorbs2 may therefore represent a potential therapeutic strategy for the treatment of cardiovascular complications in T1D.

## Supporting information

Supplemental Results

## Author Contributions

X Xiong, X. Sun, and T Lu performed experiments and analyzed data; BR. Stanga, RC. Daly, KL. Greason, JM. Stulak, PC. Tang, PJ. Spencer, PG. Rowse, JJ. Maleszewski, and Y. Cha enrolled patients and collected human atrial specimens; H. Lee and SJ. Asirvatham discussed results and edited the manuscript; T. Lu designed and performed experiments, analyzed data, and wrote the manuscript.

## Availability of Data and Materials

Data from this study are available upon request to the corresponding author.

## Declaration of generative AI and AI-assisted technologies in the writing process

This work was conducted without AI assistance, except for grammar and spelling verification using ChatGPT.

## Abbreviations

BK channel: large conductance Ca^2+^-activated potassium channel
BK-α: BK channel α subunit
BK-β1: BK channel β1 subunit
DM: diabetes mellitus
IBTX: iberiotoxin
LAD: left anterior descending
NOD: non-obese diabetes
pA/pF: picoamperes/picofarads
Po: open probability
T1D: type 1 diabetes
T2D: type 2 diabetes
RBP: RNA-binding protein
SMC: smooth muscle cell
Sorbs2: Src homology 3 domain-containing protein 2
STZ: streptozotocin
UTR: untranslated region
WT: wild type

