## Supplemental Results for "Regulation of Coronary BK Channel α-Subunit Expression and Function by the RNA-Binding Protein Sorbs2 in Type 1 Diabetes Mellitus"

### SUPPLEMENTAL MATERIALS

#### 1. Results

##### 1.1 Synthesis of the untranslated region (UTR) fragments of BK-α and BK-β1 mRNAs

Predicted Sorbs2 binding sites were identified using the RBPsuite 2.0 web service. The five highest-scoring binding sites within the 3’- and 5’-UTRs of BK-α and BK-β1 mRNAs were selected and amplified by PCR using primers containing the T7 RNA polymerase promoter sequence (5’-TAATACGACTCACTATA-3’) at their 5’ ends (Supplemental Table 1). The PCR products were purified and verified by agarose gel electrophoresis (Supplemental Figure 1).

### Supplemental Table 1: Sequences of BK-α and BK-β1 mRNA UTR Fragments and Corresponding PCR Primers

| Name | Fragment RNA Sequence | Forward Primer | Reverse Primer |
| --- | --- | --- | --- |
| BK-α 5’-UTR fragment 1 | (-81) 5’-gcuguugauggguguucgggguggcgcuggcggcgggaggagcucccucgagccccugcgccugccgccc-3’ (-10) | 5’-taatacgactcactatagctgttgatgggtgttcg-3’ | 5’-agctagcaatgggcggcagg-3’ |
| BK-α 3’-UTR fragment 2 | (4465) 5’-uuagaagaaagagcuucuuguaacauuucugcaguugccagaucagguuuaagcaaccagcucaggauau-3’ (4534) | 5′-taatacgactcactataaccagctcaggatatgggga-3’ | 5’-taaagaatggcggaggaggc-3’ |
| BK-α 3’-UTR fragment 3 | (4635) 5’-ggggaaggguuauaggcacaccuagaaugugaaggucgugagccagaggcacccaagagcagacucuguu-3’ (4604) | 5′-taatacgactcactatatgtttcatacttctaaggcaccca-3’ | 5’-tgttcaccaactttcaggct-3’ |
| BK-α 3’-UTR fragment 4 | (4675) 5’-gucauguggacugugggagagucugcuauguucuuuucccugcucagagcuuuuagccugaaaguuggug-3’ (4744) | 5′-taatacgactcactatatccagtgtttcttatcctttgtttat-3’ | 5’-tccccatatcctgagctggt-3’ |
| BK-α 3’-UTR fragment 5 | (4922) 5’-agaaaaccaaccaaccaacuaaccaaccaaccaaccaaccaaccaaccaaaaaccaguaaac-3’ (4983) | 5′-taatacgactcactataggctttccttggttgaattgct-3’ | 5’-gtttactggtttttggttgg-3’ |
| BK-β1 5’-UTR fragment 1 | (-223) 5’-ggaguuuuuaucccggggcaagcugugugcucagacuugaccauguuugggcauggaggcucgacccagaugggacugagacugcuucccuggagaccagcugggagaccaaacuuccugcuagagcucccaggccugacuugggguggggguggggguggggcgaguggagagaaaccaucugccagcc-3’ (-44) | 5’-taatacgactcactataggagtttttatcccggggca-3’ | 5’-ggctggcagatggtttctct-3’ |
| BK-β1 3’-UTR fragment 2 | (375) 5’-uucccauugacagggcaacugaauguacugcuuuuuguuaaggacauuaagucucucucucucucucucucucucucucucucucucugugugugugugugugugucugucucucucucucugucucucucucugucucucacacacacacaccucuaaaauuuaaaaauacugcuauccuucaguauccacagggaccaguucugcgacuugcucagaugucacaaaucccuucuauaaagugaugcagucucgguugcggaagcucuguccaccuuu-3’ (655) | 5’**-**taatacgactcactatattcccattgacagggcaact-3’ | 5’-aaaggtggacagagcttccg-3’ |
| BK-β1 3’-UTR fragment 3 | (1095) 5’-ggcuucgagaggcuguuucucccaucagagacaagcugggaagacacaguuguuaggcccccuggauggaaggaaggcgcuuacuuaguugagcauuuguagcuuccuguugcugaugcuuucaccauguccccuauaaacacagguguugggcauuugacacaguuaauguucacagcauucagaugcaaucgggguuagaaugaugccccuaagauggcaccguuggcuuuacaggcacaguaagagagaaagaggcaagaccugagguaacagguugugcugccgugccuuuugguguucucuccacaugcagaugaugucaccacacuggauuugacacuucucuccaggcagcccugaugucgccuguggcccuccaguuucuuauccguggccccuccucucaaggaaaaauagcucaucauuccccaaggc-3’ (1532) | 5’**-**taatacgactcactatagtgggcatttgagcgtgatg-3’ | 5’**-**gccttggggaatgatgagct-3’ |
| BK-β1 3’-UTR fragment 4 | (2000) 5’-gugggcauuugagcgugauggacuuagaggugggagaaagaugaucuuggcagcaauggcugccugggaacagagaggccuccccuguccugaauaggucacugcuaaugagugucaggugcuuucuguauucuugcauugauucuuauaggccaugacucaugucugcaaaggaguacccgguccauuucucagguguccuuuuuuccuaaaucggccuccacauggggaucagagucaucaggaccccugggcuucugaucua-3’ (2264) | 5’-taatacgactcactatagtgggcatttgagcgtgatg-3’ | 5’-tagatcagaagcccaggggt-3’ |
| BK-β1 3’-UTR fragment 5 | (2946) 5’-ugccucaguggcuaaggguguguguguggcucuugcagaugaccugggucugauucucagcgccuacaucagguagcucacagcugucuguaacuccagcugcagggagguugauaccucucgguuccaugggcaccugcacucaagugcacacacauguguacacacacacacacacacacacacacacacacacuuaaaaauaaaaauaaaucuuuuaaaaugcaaaacgauaagcuuucucuugguugg-3’ (3197) | 5’-taatacgactcactatatgcctcagtggctaagggtgtg-3’ | 5’-ccaaccaagagaaagcttatcgt-3’ |

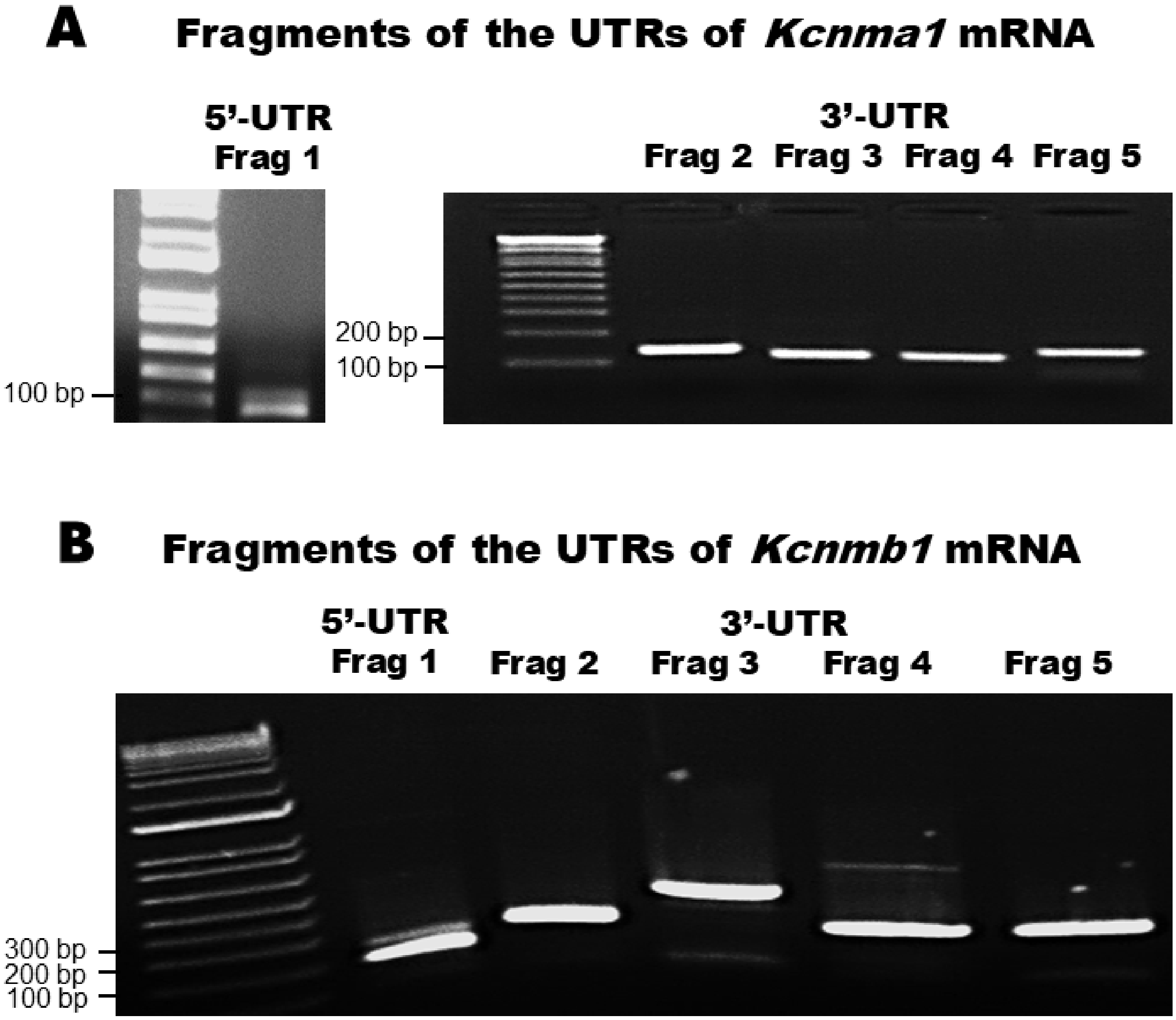


**Supplemental Figure 1. UTR fragments of mouse coronary *Kcnma1* and *Kcnmb1* mRNAs**

Predicted UTR fragments were amplified by PCR using primers containing the T7 RNA polymerase promoter sequence (5’-TAATACGACTCACTATA-3’) at their 5’ ends. This strategy incorporated the T7 promoter into each amplified DNA template, enabling subsequent transcription *in vitro*. The PCR products corresponding to the UTR segments of *Kcnma1* (**A**) and Kcnmb1 mRNAs (**B**) were purified and analyzed by agarose gel electrophoresis.
